# Hunger-dependent serotonergic modulation of odor attraction in *Drosophila* larvae

**DOI:** 10.64898/2026.12.09.772498

**Authors:** Hari Pradeep Narayanan, Jonathan Christopher Ernst, Katrin Vogt

## Abstract

Animals navigate complex environments by integrating sensory information with their internal state to make adaptive decisions. During foraging, attractive odor gradients guide animals towards potential food sources. Here, we investigated how food deprivation modulates responses to food-related odors and the underlying neural circuits in *Drosophila* larvae. Using multidimensional behavioral analyses, we found that hungry larvae show enhanced attraction towards innately attractive odors, reflected in increased approach and prolonged dwelling at odor sources. We further show that full appetitive odor responses require multiple cell types in the larval antennal lobe, revealing a distributed contribution of early olfactory circuits to attractive behavior. Despite activating distinct olfactory receptors, hunger-dependent modulation across different odors relies on serotonin. Larvae lacking serotonin failed to show enhanced odor approach and persistence. In contrast to hunger modulation of aversive odor responses, which we previously linked to a single serotonergic neuron, appetitive odor modulation requires additional serotonergic cell types. Furthermore, neurons expressing the serotonin receptors 5-HT1A and 5-HT7 are required for this modulation. Our findings reveal how distributed olfactory processing and serotonergic neuromodulation shape hunger-dependent odor attraction and establish multidimensional behavioral quantification as a powerful approach to uncovering distinct neural contributions to complex behavior.

## INTRODUCTION

Olfaction enables animals to detect and respond to ecologically relevant cues, guiding behaviors such as mating and foraging that are essential for survival (Finnerty et al., 2022; Marin et al., 2021; Steele et al., 2023). When foraging, animals can detect most food sources via their odors from a distance and navigate towards them for feeding (Demir et al., 2020; Edmaier et al., 2026; Fishilevich et al., 2005; Kreher et al., 2005; Tastekin et al., 2018; Wechsler & Bhandawat, 2023). Finding nutritious food sources is especially important when animals face starvation, thus, under these conditions, olfactory sensing of food odors and the choice for nutritious food sources is often modulated and enhanced (Ahmad et al., 2015; Brünner et al., 2020; Horio & Liberles, 2021; Ko et al., 2015; Wang et al., 2013). Although changes in internal state can even promote the approach towards normally aversive odor sources (Vogt et al., 2021), hunger should particularly enhance the attraction to appetitive, food-related odors and increase the motivation to remain in their vicinity, thereby promoting food seeking and increasing the likelihood of finding sufficient nutrition for survival and reproduction. However, whether hunger-dependent modulation of appetitive and aversive olfactory responses relies on distinct neural mechanisms remains poorly understood.

Olfactory processing is well studied in *Drosophila melanogaster*; thus, investigating the fruit fly nervous system allows the understanding of odor processing at a very granular scale (Fulton et al., 2024; Masse et al., 2009). In *Drosophila* larvae, we have access to the full connectome (Berck et al., 2016; Winding et al., 2023) and a rich genetic toolkit to manipulate neural circuits. This allows us to decipher and distinguish the cells crucial for olfactory processing and state-dependent modulation in fed and food-deprived animals. The complexity of the larval olfactory system is comparable to that in adult flies, mice, and humans (Buck & Axel, 1991; Fulton et al., 2024; Masse et al., 2009); however, with fewer cells. The 21 olfactory receptor neurons (ORNs), each expressing a specific odorant receptor, bring olfactory information to the larval antennal lobe (AL) in the central brain. They connect 1:1 to 21 uniglomerular projection neurons (uPNs) in the larval AL, as well as to specific local inhibitory neurons (LNs) and multiglomerular projection neurons (mPNs) (Berck et al., 2016; Vogt et al., 2021). From the larval AL, the different PNs send olfactory information to higher brain regions, such as the mushroom body and the lateral horn.

*Drosophila melanogaster* flies modify their response to food and non-food odors after food deprivation, for example, through direct modulation of ORN axons by tachykinin, small Neuropeptide F, or CCHa1 amide neuropeptides (Farhan et al., 2013; Ko et al., 2015; Root et al., 2011). In food-deprived adults and larvae, low insulin modifies the neuropeptidergic receptor expression in the ORNs (Slankster et al., 2020). These modulations affect the earliest possible target, the sensory neurons; however, food deprivation can also affect downstream brain regions, such as interneurons in the ventral nerve chord (VNC), the AL or neurons in the mushroom body (de Tredern et al., 2025; Tsao et al., 2018; Vogt et al., 2021).

Serotonin is a conserved neurotransmitter that modulates neural circuits upon changes in internal states, such as hunger, across phyla (Aznar & Hervig, 2016; Brill et al., 2016; Siemann et al., 2017; van Galen et al., 2021). In our previous study, we deciphered the detailed mechanism of how hunger modulates serotonin release and neural activity in the larval AL in response to aversive odors. Activation of a single serotonergic cell type, the contralaterally projecting serotonergic deutocerebral (CSD) neuron, was sufficient to induce hunger-like attraction towards the normally aversive odor Geranyl Acetate in fly larvae (Vogt et al., 2021). The CSD neuron is a descending, long-range neuron that projects from the higher brain onto the larval AL, where it modulates different cell types, such as LNs and PNs. These larval AL target neurons are modulated via two of the five existing serotonin receptors in *Drosophila*: the inhibitory 5-HT1AR and the excitatory 5-HT7R (Huser et al., 2017; Vogt et al., 2021).

We now asked whether the neural processing of attractive odors is modulated in the same way as that of aversive odors after food deprivation. Larvae are more attracted to several appetitive odors after starvation in a two-choice assay; however, with a highly variable preference index (PI) (Odell et al., 2022; Sen et al., 2026; Slankster et al., 2020). While hunger is expected to increase the motivational value of food-related odors, it remains unclear how this translates into behavioral responses. In particular, whether hunger enhances odor attraction, increases the time spent near attractive odor sources, or affects both aspects of odor-guided behavior has received comparatively little attention. Here, we investigated how hunger modulates larval responses to appetitive odors by quantifying several aspects of odor-guided behavior, including odor preference, source occupancy, and dwell time. We identified several larval AL cell types that are required for normal behavioral responses to the food-related odor ethyl acetate (EA), including an LN and a mPN. Food deprivation robustly enhanced behavioral responses to EA, and this effect extended to other appetitive odors, including pentyl acetate (PA) and 1-pentanol (1-P). This hunger-dependent enhancement was not observed in serotonin mutant larvae across all three odors. Further manipulations of serotonergic neurons and serotonin receptors revealed that serotonergic signaling is essential for hunger-dependent modulation of appetitive odor responses. The involvement of multiple serotonergic cell types and receptors points to a distributed modulatory mechanism within and beyond the larval AL. Together, our findings show that hunger enhances attraction towards appetitive odors by recruiting multiple neuronal populations and serotonergic signaling, providing insight into how internal state shapes olfactory-guided behavior.

## MATERIALS & METHODS

### Animal stocks and husbandry

Flies were raised on a standard cornmeal diet under controlled conditions (25 °C, 60% relative humidity, 12 h light/12 h dark cycle). Egg laying was allowed for 48h, after which adults were removed from the vials. Larvae were allowed to develop for 4-6 days, and early third-instar individuals were used for experiments.

### Transgenic lines

Mutant fly lines and *GAL4/UAS* crosses for experiments were maintained as mentioned above and crossed with a specific number of animals to maintain similar conditions during development. For a single cross, at least 10 *X-GAL4* driver line males and 25 *UAS-X* female virgins were collected and allowed to mate. Control crosses for both the UAS line and the GAL4-driver line crossed to WT were made with the same sex ratio. WT experiments were performed with the Canton-S strain. The mutant lines were not backcrossed to WT background, but validation with multiple genetic crosses controlled for genetic background effects. Stocks were obtained from the Bloomington Drosophila Stock Center (BDSC) or courtesy of other labs, with particular thanks to the Rosbash lab, Pankratz lab and Straw lab.

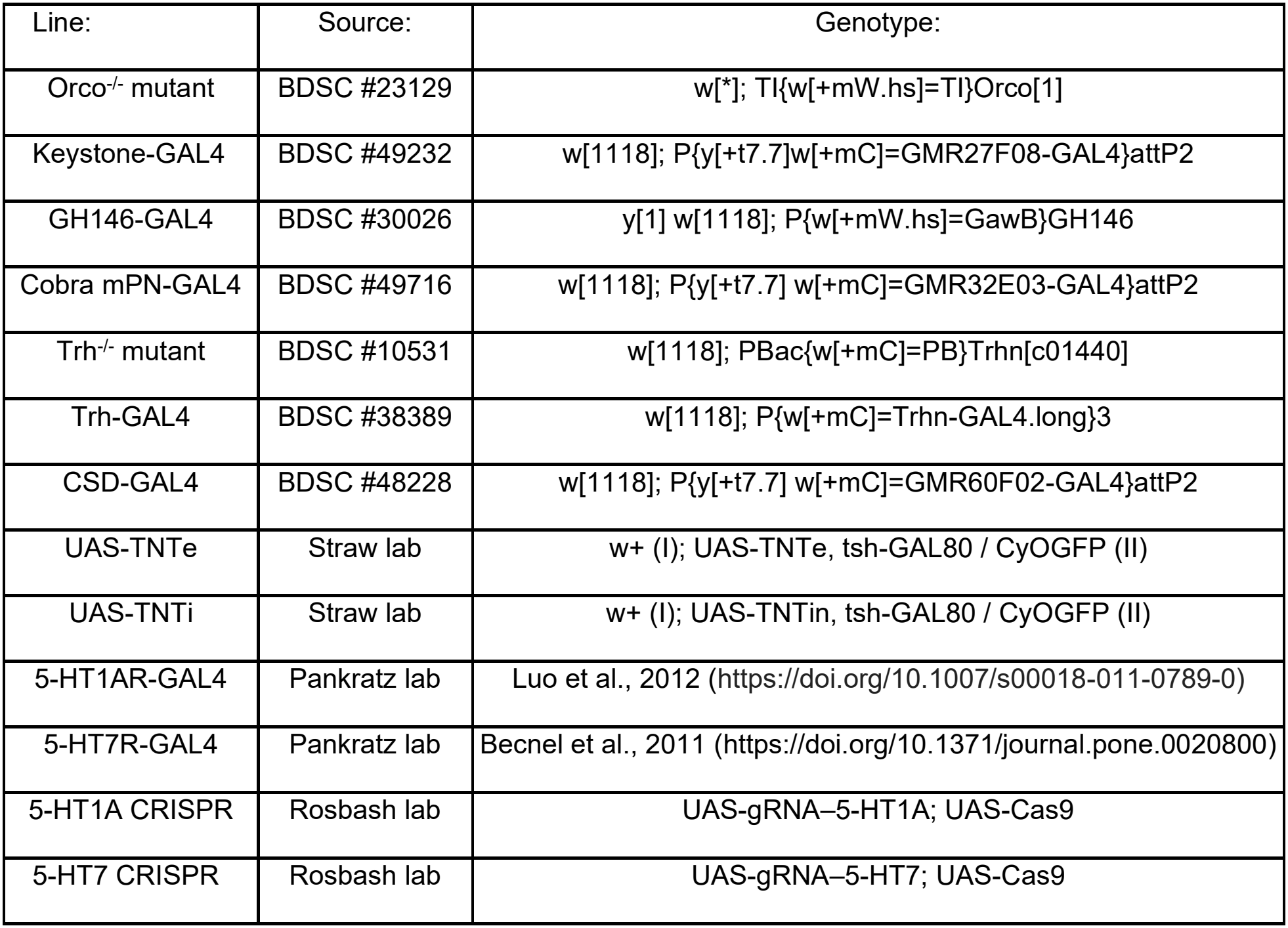

### Behavioural Experiments

Early third-instar larvae were removed from the fly food medium and washed multiple times in DI water to remove any food residue. “Fed” larvae were tested immediately after washing. “Food-deprived” larvae were placed into a shallow Petri dish with tap water for 5-7 hours, then washed once again and tested.

At the start of the experiment, 15 larvae were placed in the centre of a 25 × 25 cm Petri dish square arena, filled with a 2% agarose substrate (CAS-Nummer: 9002-18-0). Testing a group of larvae, we accounted for the effect of social interactions (Mudunuri et al., 2026). 200 μl of stimulus solution (H_2_O or diluted odor solution) was pipetted into a small odor cup (diameter 1cm) and placed at the centre of one of the edges of the plate. Experiments were conducted with the lid of the arena closed. Each odor dilution was prepared from the pure odor in stock and H_2_O: ethyl acetate (CAS-Nummer: 141-78-6), pentyl acetate (CAS-Nummer: 628-63-7), and 1-pentanol (CAS-Nummer: 71-41-0).

The arena was placed in a light-tight box and recorded for 10 minutes using a Basler camera (acA2040-90umNIR) at 1 frame per second, under uniform infrared lighting using LED strips beneath the setup (SOLAROX LED strip infrared 940 nm). Each condition was repeated for at least 6 trials of 15 larvae each. Automated tracking was performed using the TRex software (Walter & Couzin, 2021), a freely available markerless tracking application. After generating .csv files for each larva accounting for the (X, Y) position and speed from the TGrabs -TRex pipeline, further analysis was performed through custom Python scripts.

### Data Analysis Preference index

At each frame, the preference index of a group is the number of larvae in the bottom third of the arena (*y* ≤ 10 cm, the odour-source side, Zone 1) minus the number in the top third (*y* ≥ 20 cm, Zone 3), divided by the total number of larvae tracked at that frame (all Zones, camera field of view is 30 x 30 cm). Larvae in the middle third (Zone 2) count toward the total, so the index ranges from −1 (all larvae in the top zone) to +1 (all in the bottom zone), with 0 indicating no preference. Per-frame values were averaged over each time bin of 100 frames to give one value per tested group per bin. Condition-level values are the mean of group values, shown ± SEM across groups.

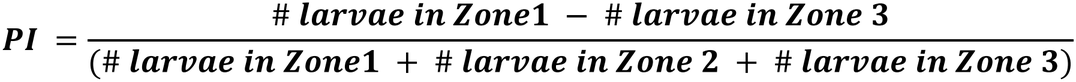

### Current occupancy

At each frame, the occupancy of a group is the fraction of tracked larvae located inside the odor target zone, a circle of radius *r* cm (5 cm if not indicated differently) centred on the odor source. It ranges from 0 (no larvae inside) to 1 (all larvae inside). Per-frame values were averaged over each time bin of 100 frames to give one value per tested group per bin. Condition-level values are the mean of group values, shown ± SEM across groups.

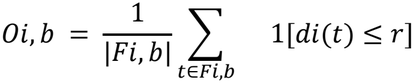

Where *i* corresponds to the individual larva being tracked,
*b* is the bin containing the individual at frame *t*, *b* = *B[t/B]* where *B* is the bin size.
*d* refers to the distance of the individual from the odour cup,
*r* is the assigned success radius as measured from the odour cup,
*F* is the total number of frames that a larva is recorded.

### Dwell time

Dwell time is the total number of frames/seconds an individual spent inside the success radius from its first entry onward. Individuals that never entered the radius are excluded, so each condition’s distribution describes only individuals that reached the odor target zone (5 cm). Each point is one individual, and the violin plot describes the whole data range.

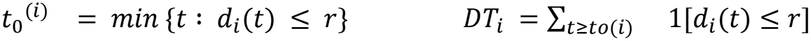

where *t*_0_ refers to the earliest timepoint that an individual *i* is within the success radius, defined as when the individual’s distance *d* is less than the success radius *r*.

### Statistical Analysis

#### Preference Index and Current Occupancy

Preference index and occupancy were compared between each pair of conditions at each time bin using a non-parametric two-sided Mann-Whitney U test, which does not assume normality. Within each pair of conditions, p-values across bins were adjusted with the Benjamini-Hochberg procedure to control the false discovery rate (FDR) at 0.05.

#### Dwell Time

Dwell time was compared between each pair of conditions using the non-parametric two-sided Mann-Whitney U test, a rank-based test that does not assume normality. P-values were adjusted across the pair of conditions with the Benjamini-Hochberg procedure (FDR 0.05). Medians and median differences are reported descriptively. Only replicates that entered the success radius are included, so the test compares dwell time among those that reached the target.

#### Connectomics Analysis

EM reconstructions and synaptic connections of larval antennal lobe cell types were reanalyzed from published data in Berck et al. (2016) using the publicly available CATMAID online tool (https://l1em.catmaid.virtualflybrain.org/).

## RESULTS

### Neural requirements for attractive odor navigation and odor persistence

To investigate how *Drosophila* larvae respond to different odors, we exposed them to a single odor source in a 25 x 25 cm arena and recorded their behavior for 10 minutes at 1 fps (Fig. 1A). 15 larvae were placed in the middle of the arena on a 2M agar substrate. We placed 200 μl of odors diluted in DI water in a small cup (diameter = 1 cm) and positioned it in the middle of one of the arena borders (on the bottom in Figure 1A). We analyzed larval tracks using TRex software (Walter & Couzin, 2021) and obtained X/Y positions of all animals over time. This allowed us to calculate a classical Preference Index (PI, Fig. 1A/B), indicating the distribution of larvae on the side with the odor and on the opposite side of the arena at every time point. Additionally, we also quantified how many larvae reached and occupied the space around the odor cup (5 cm radius) at any time during the experiment (Current Occupancy, Fig. 1C), and how long larvae stayed in the vicinity of the odor source once they successfully reached it (Dwell time, Fig. 1D).

**Figure 1.**
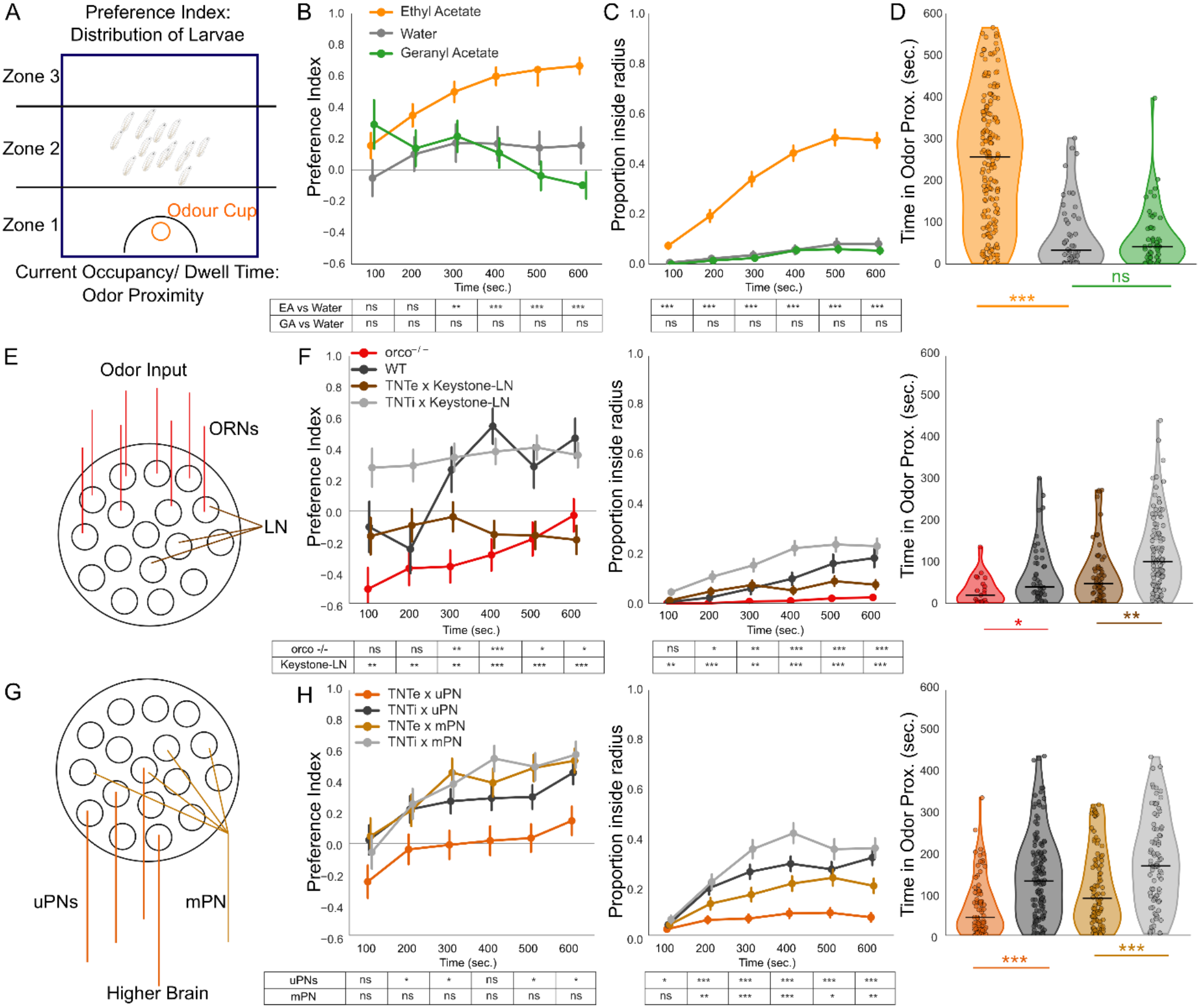
Odor approach and persistence require multiple olfactory processing neurons. **A)** Preference Index (PI) is calculated using three zones within the arena. Zone 1: odor region, Zone 2: start/neutral region, Zone 3: opposite odor region. Occupancy and dwell time describe how many larvae enter a 5 cm radius zone around the odor and how long they stay. **B)** PI over time (10 min.) for three different stimuli (Water, Geranyl Acetate (GA 10^−3^), Ethyl Acetate (EA 10^−3^). Compared to Water and Geranyl Acetate, larvae are strongly attracted to EA (p<0.05, N=8-14 Trials). **C)** Occupancy for all tested stimuli. When exposed to EA, more larvae approach the odor (p<0.05). **(D)** Dwell time for all tested stimuli. When exposed to EA, larvae stay longer at the odor (p<0.05, EA: N=167 larvae, GA: N=51 larvae, Water: N=46 larvae). **E)** Schematic of the larval antennal lobe and cell types (ORNs: Olfactory Receptor Neurons, LN: Local Interneuron) **F)** Behavioral response to EA (10^−4^) for larvae with non-functioning ORNs and silenced keystone LN. Manipulated larvae reduce PI, occupancy, and dwell time (p<0.05, N=6-9 trials, WT: N=46 larvae, orco^−/−^: N=21 larvae, keystone x TNTi=104 larvae, keystone x TNTe=61 larvae). **G)** Schematic of the larval antennal lobe and cell types (uPNs: uniglomerular Projection Neurons, mPN: Multiglomerular Projection Neuron. **(H)** Behavioral response to EA (10^−5^) for larvae with silenced uPNs or cobra mPN. uPN-silenced larvae reduce PI, occupancy, and dwell time (p<0.05, N=10 Trials, TNTi x uPN: N=125 larvae, TNTe x uPN: N=77 larvae). Cobra mPN-silenced larvae show normal PI, but reduce occupancy, and dwell time (p<0.05, N=7-8 Trials, TNTi x mPN: N=84 larvae, TNTe x mPN: N=94 larvae). We performed a non-parametric Mann-Whitney U-test for all statistical comparisons - for detailed information see Data sheet S1).

First, we tested the larval response to the solvent Water; Ethyl Acetate (EA, concentration 10^−3^), a known attractive food odor; and Geranyl Acetate (concentration 10^−3^), a known unattractive odor (Kreher et al., 2005; Vogt et al., 2021). Larvae distributed within the whole arena within 10 minutes of experiment and only accumulated at the odor source when EA was present (Figure S1). Thus, we confirmed previously published results; larvae approached EA as shown by a positive PI, whereas larvae did not show any significant attraction to Water and Geranyl Acetate (Fig. 1B, Fig. S2A).

Larvae reached the odor cup and stayed close to it for a longer time when it contained EA; however, larvae did not approach the odor cup when it contained Water or Geranyl Acetate (Fig. 1C, Figure S2). We chose a radius of 5 cm around the odor cup for this analysis, as a smaller radius around the odor source did not capture presence of larvae (3 cm), whereas bigger radii included too many larvae distant from the odor source (7-10 cm) (Figure S2B-E). The few larvae that reached the odor cup filled with Water or Geranyl Acetate stayed only for a short time in its vicinity (Dwell time within 5 cm radius, Fig. 1D, Fig. S2E). Larvae moved fastest when exposed to EA, less when only responding to the solvent control and were slowest when exposed to Geranyl Acetate (see Data Sheet S2).

Our enlarged setup and detailed behavioral quantification capture distinct behavioral aspects and will be used to describe the larval response to attractive odors. We first tested how manipulating distinct cell types within the olfactory processing pathway affects normal attractive responses to the food odor EA. For future experiments we chose an intermediate concentration of EA (10^−4^ to 10^−5^), which could be sensed and was attractive for naive larvae, but they did not accumulate quickly at the odor source (Figure S2).

In fly larvae, odors are sensed by olfactory receptor neurons (ORNs), which then send the information to the brain, specifically, the larval AL (Fig. 1). Within the larval AL, local interneurons (LNs), such as broad LNs, picky LNs, and the keystone LN, provide inhibition onto different larval AL cell types (Berck et al., 2016; Odell et al., 2022; Vogt et al., 2021). From the larval AL, different types of projection neurons (PNs) send the odor information to higher brain centers, such as the mushroom body or the lateral horn. Previous studies have shown that the 21 ORNs and the 21 uniglomerular projection neurons (uPNs), which connect in a 1-1 manner in specific glomeruli in the larval AL, are required for normal odor responses to most odors (Fishilevich et al., 2005; Kreher et al., 2005). Additionally, multiglomerular projection neurons (mPNs), such as the cobra mPN, receive input from multiple ORNs across glomeruli and project to higher brain regions (Berck et al., 2016; Vogt et al., 2021). Their role in innate attractive odor responses has not been investigated so far.

The food odor EA activates mainly 42a/42b ORNs (Fishilevich et al., 2005; Si et al., 2019). Based on connectome analysis, these ORNs connect to all the cell types we chose to investigate, such as their specific uPNs, to the GABAergic keystone LN and to the cobra mPN (Fig. S3)(Berck et al., 2016). Keystone LN strongly inhibits 42a/42b ORNs/uPNs; thus, these neurons connect in a feedforward inhibition motif. We tested *Orco^−/−^* mutants and larvae with silenced keystone LNs (*R27F08-GAL4 x UAS-TNTe*) (Odell et al., 2022), uPNs (*GH146-GAL4 x UAS-TNTe*) or cobra mPNs (*R32E03-GAL4 x UAS-TNTe*), respectively, in the EA preference assay (concentration 10^−4^ to 10^−5^). *Orco^−/−^* mutant larvae have nonfunctional olfactory receptors, as these cannot form a functional unit with the mutated OR co-receptor. The expression of Tetanus toxin (*UAS-TNT*) in the target cells silences chemical synaptic transmission (Sweeney et al., 1995). As genetics controls, we crossed the GAL4 lines to *UAS-TNTi*, an inactive version of TNT. When calculating the PI, we did not find a significant odor response in *Orco^−/−^* mutants, keystone-silenced, and uPN-silenced larvae; however, larvae with silenced mPNs show normal odor preference (Fig. 1F/H). These findings are in line with published results (Odell et al., 2022; Vogt et al., 2021). In all these genetic manipulations, movement speed was not affected over the whole time of the experiment (see Data sheet S2). When analyzing occupancy and dwell time, we found that *Orco^−/−^* mutants, keystone-silenced, and uPN-silenced larvae do not approach the odor or dwell at the odor source, even when they encounter it (Fig. 1F/H). In cobra mPN-silenced larvae, we also find a significant decrease in the number of larvae occupying the odor area and in dwell time compared to the control. Cobra mPN-silenced larvae were also slightly slower compared to the corresponding TNTi control (see Data Sheet 2). Thus, although we find no impairment when calculating the classically used PI, larvae with silenced cobra mPN reduced odor-source interactions (Fig. 1H). Our results suggest that larvae require multiple olfactory processing cell types, including the keystone LN and the cobra mPN, for a normal attractive odor response behavior.

### Serotonin is required for enhanced odor attraction and persistence after food deprivation across odors

We next asked whether and how food deprivation modulates attractive odor navigation and persistence. Therefore, we collected larvae and food-deprived them for 5-7 hours before testing them in the preference assay to different attractive odors. We selected three odors based on published innate attractive preference (Kreher et al., 2008; Vogt et al., 2021), and their different ORN activation patterns; EA activates OR42b and OR42a preferentially, Pentyl Acetate (PA) broadly activates OR35a, OR85c, OR33b/47a, and OR13a, whereas 1-Pentanol (1-P) specifically activates OR35a, OR67b, and OR13a (Si et al., 2019).

When exposed to EA 10^−4^, fed larvae showed little attraction and odor occupancy, but relatively high odor dwell time; however, after food deprivation, they had a significantly increased PI, higher occupancy, and showed a small tendency towards higher dwell time (Fig. 2A). The same pattern was found for other attractive odors, such as PA 10^−4^ and 1-P 10^−2^ (Fig. 2B-C). Concentrations were chosen based on preliminary experiments, to induce similar responses as for EA 10^−4^ in the fed state. When testing food deprived larvae with PA, all measurements were significantly enhanced. When testing with 1-P, we found a tendency towards a higher PI and a significant increase in occupancy and dwell time.

**Figure 2.**
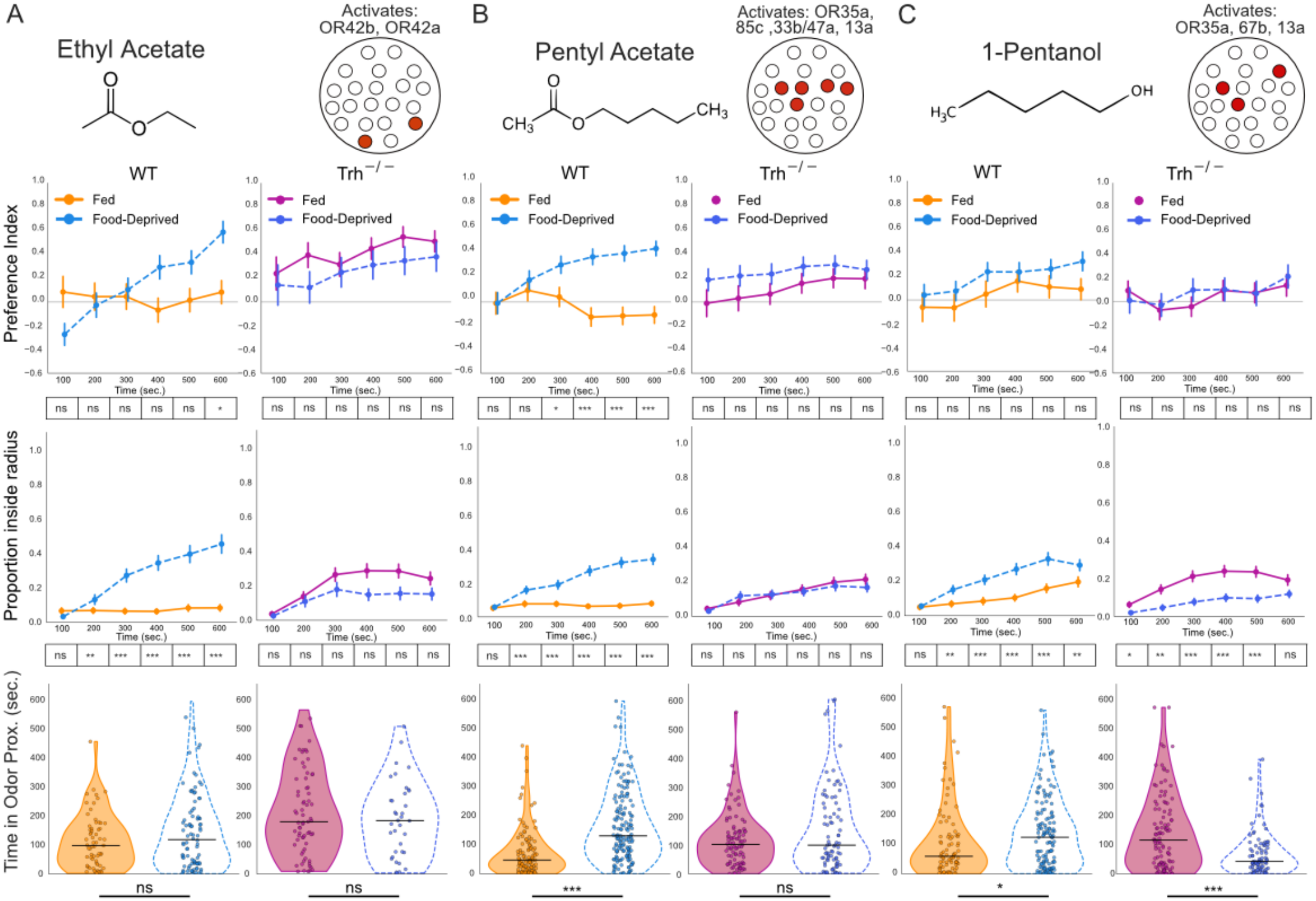
Increased odor preference and persistence after food deprivation is mediated by serotonin. **(A)** Ethyl acetate (EA 10^−4^) preferentially activates OR42a/OR42b. After food deprivation, PI and odor occupancy increase (p<0.05, N=9-12 trials), whereas dwell time does not change (p>0.05, fed: N=63 larvae, food deprived: N=88 larvae) in wild-type larvae. For Trh^−/−^ mutant larvae, we find no increase in odor response after food deprivation (p>0.05, N=6-8 Trials, fed: N=69 larvae, food deprived: N=36 larvae). **(B)** Pentyl Acetae (PA 10^−4^) preferentially activates OR35a, OR85c, and OR33b/47a. After food deprivation, PI, odor occupancy and dwell time (fed: N=109 larvae, food deprived: N=154 larvae) increase significantly (p<0.05, N = 14 trials) in wild-type larvae. For Trh^−/−^ mutant larvae, we find no significant changes after food deprivation (p>0.05, N = 8-11 trials, fed: N=90 larvae, food deprived: N=83 larvae). **(C)** 1-Pentanol (1-P 10^−2^) preferentially activates OR35a, OR67b, and OR13a. After food deprivation, odor occupancy and dwell time increase (p<0.05, fed: N=87 larvae, food deprived: N=129 larvae), whereas PI does not change (p>0.05, N=11 trials) in wild-type larvae. For Trh^−/−^ mutant larvae, PI does not change after food deprivation (p>0.05, N=9-11 trials), whereas occupancy and dwell time decrease (p<0.05, fed: N=108 larvae, food deprived: N=84 larvae). We performed a non-parametric Mann-Whitney U-test for all statistical comparisons - for detailed information see Data sheet S1.

Previously, we showed that hunger-dependent attraction towards Geranyl Acetate is mediated by the neuromodulator serotonin (Vogt et al., 2021). We now investigated the role of serotonin in hunger-dependent enhancement of attractive odor responses by testing a tryptophan hydroxylase (*Trh^−/−^*) mutant. *Trh^−/−^* mutants cannot synthesize serotonin from tryptophan (Neckameyer et al., 2007). For all three tested odors, *Trh^−/−^* mutants showed no significant difference in PI when comparing fed and food-deprived larvae (Fig. 2A-C). Similarly, we saw no increase in odor occupancy, and larvae did not increase odor dwell time after food deprivation. Additionally, for all tested odors, WT larvae increased their overall speed when food deprived, this increase in speed was not found in *Trh^−/−^* mutants (see Data Sheet 2). Based on these results, we conclude that all hunger-induced behavioral changes, including preference, locomotion and persistence, depend on the presence of the neuromodulator serotonin in fly larvae.

### Several serotonin-releasing cell types are required for state dependent behavioral changes

We next asked whether specific serotonergic cell types are required for enhanced odor attraction after food deprivation with a focus on EA responses. The larva has multiple serotonin-releasing neurons in the brain and the VNC (Huser et al., 2012; Schoofs et al., 2024). We first used a broadly expressing *Trh-GAL*4 line, which labels many, but not all, serotonergic neurons in the larval brain and VNC (Huser et al., 2012). We silenced neurons by expressing tetanus toxin (*UAS-TNTE*) and restricted expression to the brain by additionally expressing GAL80 in the VNC (*tsh-GAL80*) (Fig. 3A). Silencing Trh-positive neurons did not affect the PI, but reduced odor occupancy and dwell time compared to controls in fed and food-deprived larvae (Fig. 3A). Nevertheless, occupancy and dwell time remained higher in food-deprived than in fed larvae, indicating that hunger-dependent enhancement of odor persistence was attenuated but not abolished. The increase in locomotor speed following food deprivation was unaffected by Trh-neuron silencing (Data Sheet 2). These findings suggest that Trh-GAL4-positive neurons contribute to hunger-dependent modulation of odor persistence, potentially in concert with other serotonergic neurons.

**Figure 3.**
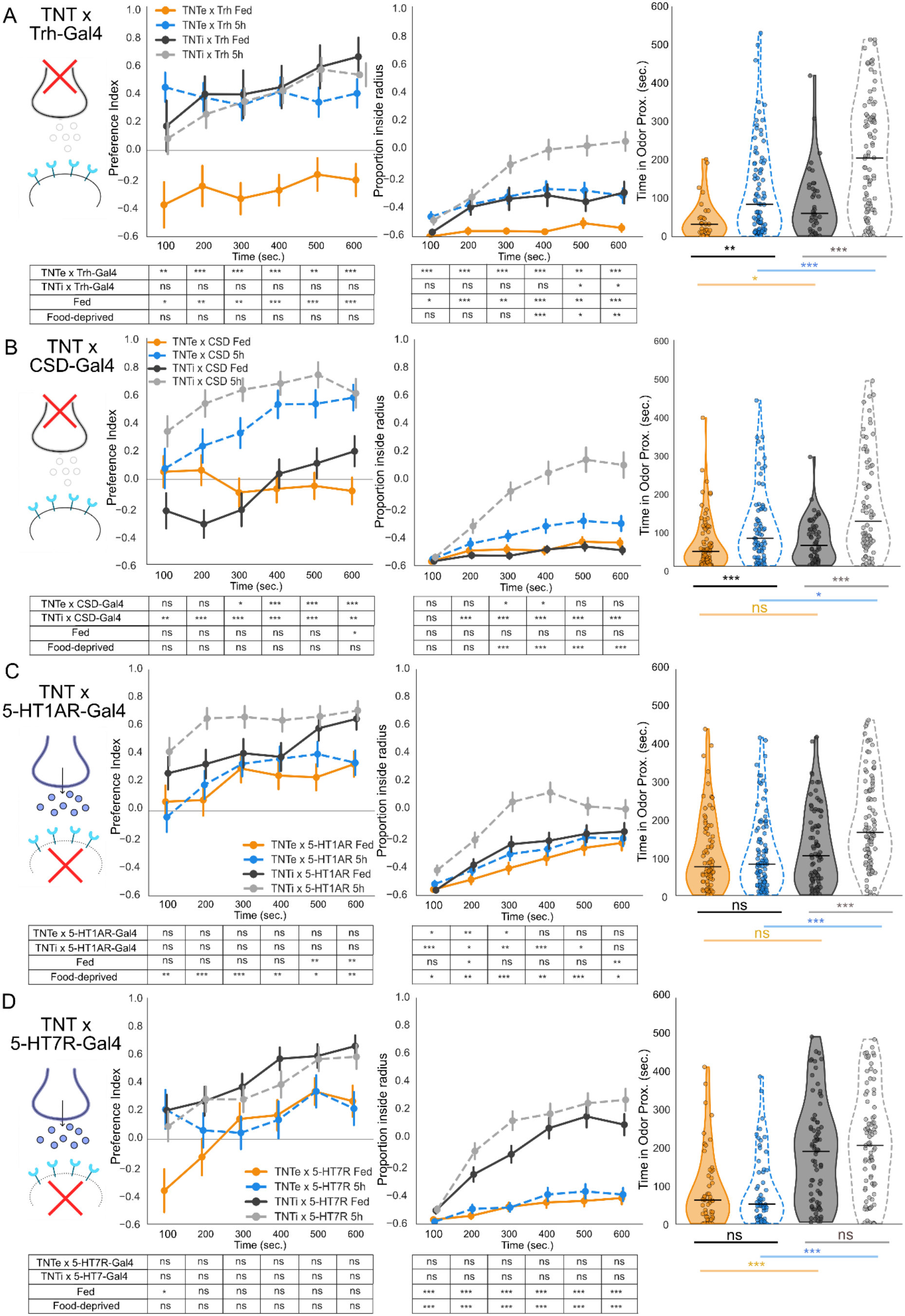
Requirement of serotonergic and serotonin receptor-expressing neurons for hunger-dependent modulation. **(A)** Behavioral response to EA (10^−4^) for larvae with silenced Trh-expressing neurons. When fed, manipulated larvae reduce PI, occupancy, and dwell time (p<0.05, N=6-7 trials, TNTi: N=39 larvae, TNTe: N=29 larvae). Upon food deprivation, control and manipulated larvae increase occupancy and dwell time (p<0.05, N=8 trials, TNTi food deprived: N=88 larvae, TNTe food deprived: N=85 larvae). Control larvae increase occupancy and dwell time compared to manipulated larvae when fed and food-deprived (p<0.05). **(B)** Behavioral response to EA (10^−4^) for larvae with silenced CSD neurons. When fed, manipulated larvae show normal PI, occupancy, and dwell time (p>0.05, N=9 trials, TNTi: N=58 larvae, TNTe: N=83 larvae). Upon food deprivation, control larvae increase PI, occupancy and dwell time (p<0.05, N=8 trials, TNTi food deprived: N=76 larvae), however manipulated larvae only consistently increase PI and dwell time (p<0.05, N=8, TNTe food deprived: N=69 larvae). Control larvae increase occupancy and dwell time compared to the manipulated larvae when food-deprived (p<0.05). **(C)** Behavioral response to EA (10^−5^) for larvae lacking 5-HT1AR-expressing neurons. When fed, manipulated larvae show normal PI, occupancy, and dwell time (p>0.05, N=8 trials, TNTi: N=86 larvae, TNTe: N=74 larvae). Upon food deprivation, control larvae consistently increase occupancy and dwell time (p<0.05, N=8 trials, TNTi food deprived: N= 93 larvae), manipulated larvae do not change their behavior (p>0.05, N=8 trials, TNTe food deprived: N=96 larvae). Control larvae increase preference index, occupancy and dwell time compared to the manipulated larvae when food-deprived (p<0.05). **(D)** Behavioral response to EA (10^−5^) for larvae lacking 5-HT7R-expressing neurons. When fed, manipulated larvae show normal PI, but reduce occupancy, and dwell time (p<0.05, N=8-9 trials, TNTi: N=79 larvae, TNTe: N=52 larvae). Upon food deprivation, manipulated larvae consistently decrease occupancy and dwell time compared to the controls (p<0.05, N=7-8 trials, TNTi food deprived: N= 87 larvae, TNTe food deprived: N=55 larvae). We performed a non-parametric Mann-Whitney U-test for all statistical comparisons - for detailed information see Data sheet S1.5h = food deprived.

We next investigated the contribution of the CSD neuron, which is not labeled by the *Trh-GAL4* line (Dacks et al., 2009; Huser et al., 2012; Vogt et al., 2021). Silencing the CSD neuron (*R60F02-GAL4*) with *UAS-TNTe* did not affect odor preference or locomotor speed (Fig. 3B, Data Sheet 2). Food deprivation increased the preference index and dwell time in both control and CSD-silenced larvae. However, the increase in odor-source occupancy observed in food-deprived controls was absent following CSD silencing. Moreover, food-deprived CSD-silenced larvae showed reduced odor-source occupancy and dwell time compared to controls, whereas no differences were generally observed between the genotypes under fed conditions. Thus, CSD silencing selectively attenuated some aspects of hunger-dependent enhancement of appetitive odor responses, while leaving the increase in preference and dwell time mostly intact. Together with our *Trh-GAL4* results, these findings suggest that multiple serotonin-releasing neurons contribute to the full modulation of appetitive odor responses. This points to a broader serotonergic contribution to hunger-dependent enhancement of appetitive odor responses than the previously described modulation of responses to innately aversive odors, which was linked to the CSD neuron (Vogt et al., 2021).

### Serotonin modulates downstream neurons via 5-HT1A and 5-HT7 receptors

To investigate which neurons are modulated by serotonin, we first silenced different cell types expressing two of the five 5-HT receptors in the fly, the 5-HT1A receptor and 5-HT7 receptor (Fig. 3C) (Huser et al., 2017; Vogt et al., 2021). These receptors were shown to be expressed specifically in olfactory processing cell types in the fly larva (Huser et al., 2017; Vogt et al., 2021). Therefore, we combined *5-HT1AR-GAL4* with *UAS-TNTE; tsh-Gal80* to silence all cells that express the 5-HT1A receptor in the central nervous system (Fig. 3E). Under fed conditions, silencing 5-HT1A receptor-expressing neurons did not affect odor responses, as PI, odor-source occupancy, and dwell time were comparable to controls.

Following food deprivation, however, these larvae failed to show the increase in PI, occupancy, and dwell time observed in control larvae, while retaining the hunger-induced increase in locomotor speed (see Data Sheet 2). Thus, 5-HT1A receptor-expressing neurons are dispensable for normal appetitive odor responses and hunger-induced locomotor activation but are required for the hunger-dependent enhancement of olfactory-guided behavior.

Next, we combined *5-HT7R-GAL4* with *UAS-TNTE; tsh-Gal80* to silence all cells that express the 5-HT7 receptor (Fig. 3D). Larvae with silenced 5-HT7R-expressing neurons showed significantly reduced odor-source occupancy and dwell time compared to controls under both fed and food-deprived conditions, indicating that these neurons contribute to normal processing of attractive olfactory stimuli. Neither control nor experimental larvae showed a significant hunger-induced enhancement of occupancy or dwell time. The increase in locomotor speed following food deprivation was nevertheless retained in the experimental group (see Data Sheet 2).

Thus, 5-HT7R-expressing neurons appear to contribute to appetitive odor responses independently of nutritional state. Together with our findings for 5-HT1A receptor-expressing neurons, these results suggest that serotonin receptor-expressing populations contribute to the regulation of appetitive olfactory behavior. This is consistent with our previous findings on serotonin-dependent modulation of responses to the aversive odor Geranyl Acetate, where we showed that attraction-promoting uPNs express 5-HT7 receptors and are modulated by serotonin specifically in food-deprived larvae (Vogt et al., 2021).

### Serotonin modulates larval AL neurons via the inhibitory 5-HT1A receptor

We next asked which cell types within the larval AL might be directly modulated by serotonin and therefore express the 5-HT1A receptor. To identify the olfactory neurons in which 5-HT1A receptor signaling is functionally required, we used cell-specific CRISPR/Cas9-mediated receptor knockout (Fig. 4A) (Schlichting et al., 2022; Vogt et al., 2021) in the previously characterized cell types (see Figure 1F-H). We then tested larval responses to EA (10⁻⁴) under fed and food-deprived conditions.

**Figure 4.**
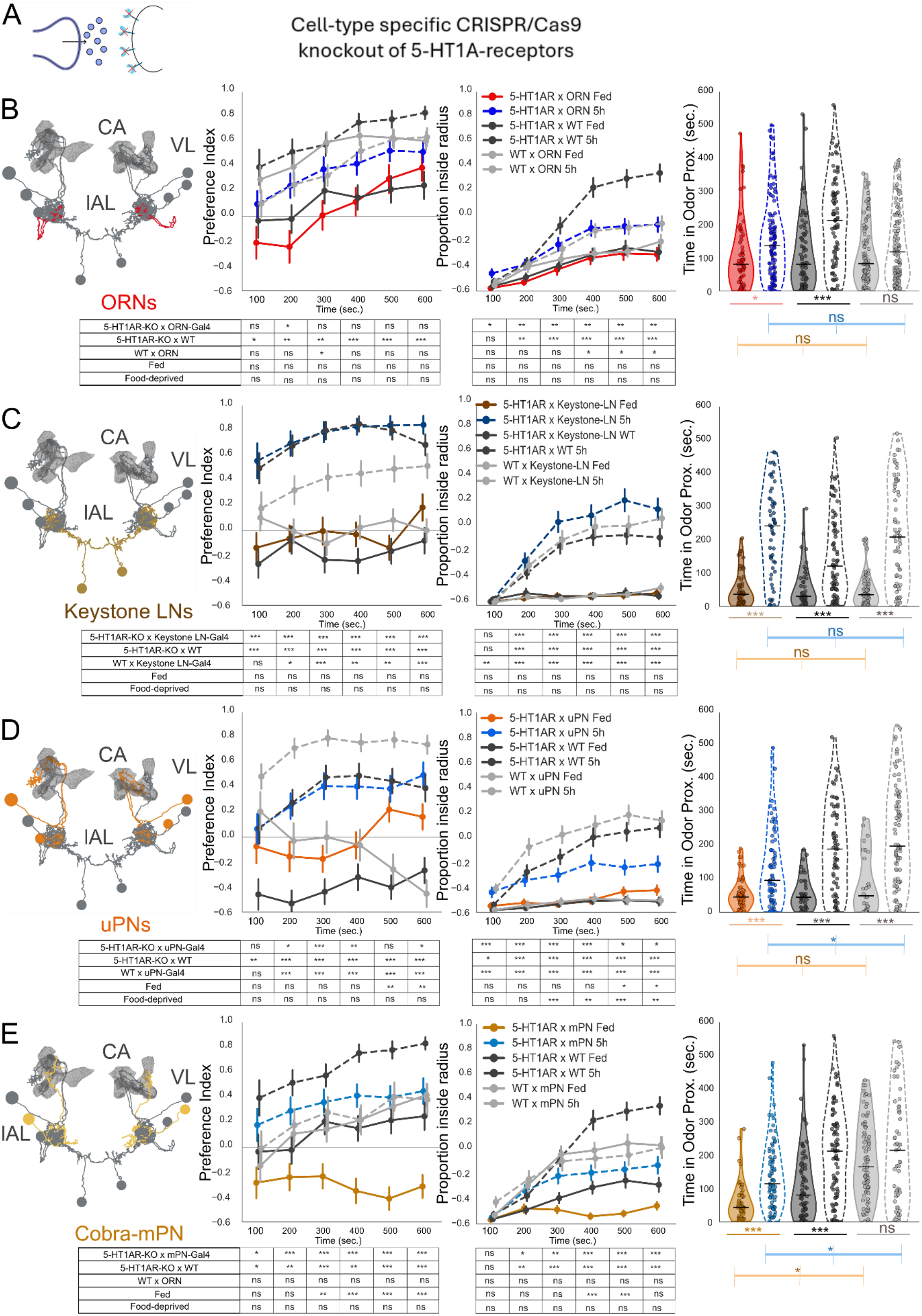
Requirement of the 5-HT1A receptor across larval AL cell types for appetitive olfactory behavior. **(A)** Schematic showing 5-HT1AR knockout using CRISPR/Cas9 cell-specific tools. **(B)** Behavioral response to EA 10^−4^ for larvae lacking 5-HT1AR in ORNs. KO larvae showed attractive odor responses similar to controls when fed and food-deprived (p>0.05, N=6-9 trials, N fed=73-96 larvae, N food-deprived=86-105 larvae). **(C)** Behavioral response to EA 10^−4^ for larvae lacking 5-HT1AR in keystone LNs. KO larvae showed attractive odor responses similar to controls when fed and food-deprived (p>0.05, N=5-9 trials, N fed=42-69 larvae, N food-deprived=56-77 larvae). **(D)** Behavioral response to EA 10^−4^ for larvae lacking 5-HT1AR in uPNs. KO larvae showed attractive odor responses similar to controls when fed (p>0.05, N=6 trials, N=26-59 larvae). Upon food deprivation, KO larvae increase PI, occupancy and dwell time (p<0.05, N=6 trials, N=69-80 larvae). Control larvae significantly increased occupancy and dwell time compared to KO larvae when food-deprived (p>0.05). **(E)** Behavioral response to EA 10^−4^ for larvae lacking 5-HT1AR in cobra mPNs. When fed, KO larvae decreased PI, occupancy and dwell time compared to control groups (p<0.05, N=6-8 trials, N fed=50-81 larvae). Upon food deprivation, all groups show similar odor attraction and occupancy, however dwell time is reduced in the KO group (p<0.05, N= 5-6 trials,N food-deprived=55-86 larvae). We performed a non-parametric Mann-Whitney U-test for all statistical comparisons - for detailed information see Data sheet S1. EM reconstruction of cell types from CATMAID. lAL = larval antennal lobe, CA = Calyx, VL = vertical lobe.

Knocking out 5-HT1A receptors in ORNs or keystone LNs did not detectably affect odor responses or locomotor speed in either nutritional state. In both cases, manipulated larvae showed behavioral responses comparable to controls (Fig. 4B/C). Similarly, when 5-HT1A receptors were knocked out in uPNs, fed larvae showed comparable, weak odor preference across genotypes and behavioral parameters (Fig. 4D). Following food deprivation, all groups showed an increased PI. However, the increases in odor-source occupancy and dwell time were significantly attenuated in larvae lacking 5-HT1A receptors in uPNs compared to controls. Finally, we knocked out 5-HT1A receptors in cobra mPNs (Fig. 4E). Under fed conditions, these larvae already showed reduced attraction to EA, with lower odor-source occupancy and dwell time compared to controls. Following food deprivation, dwell time increased relative to the fed state but remained lower than in food-deprived controls. Although locomotor speed was more variable among control larvae, the experimental group consistently showed an increase in speed following food deprivation (see Data Sheet 2).

Together, these results indicate that 5-HT1A receptor signaling is functionally required in two types of olfactory projection neurons, uPNs and cobra mPNs, but not in ORNs activated by EA or in keystone LNs. The distinct behavioral phenotypes suggest that 5-HT1A signaling in uPNs contributes particularly to the hunger-dependent enhancement of odor-source occupancy and persistence, whereas signaling in cobra mPNs also contributes to normal appetitive odor responses under fed conditions. The latter finding is consistent with a role for basal serotonergic signaling in the larval AL, although the presence of serotonin in the fed state would require further direct confirmation.

## DISCUSSION

Animals must adapt their responses to olfactory stimuli according to their internal state and the biological relevance of different odors. During food deprivation, the increased need to locate nutritional resources is expected to alter olfactory-guided behavior. Using detailed behavioral tracking and quantitative analyses, we show that food deprivation enhances larval responses to attractive odors, increasing odor preference and/or promoting prolonged dwelling near odor sources. These effects were observed across three different appetitive odors. We further demonstrate that hunger-dependent modulation of olfactory responses requires serotonergic signaling across all three odors. Focusing on the food-related odor EA, we found that hunger dependent-modulation involves a broad set of serotonergic cell types, including the CSD neuron. We also show that neurons expressing 5-HT1A or 5-HT7 receptors contribute to appetitive olfactory behavior, although their functional roles differ. Cell-specific 5-HT1A receptor knockout reveals distinct requirements in two olfactory projection neuron populations: uPNs, which contribute to hunger-dependent enhancement of odor-source engagement, and cobra mPNs, which support attractive odor responses under both fed and food-deprived conditions.

### Behavioral quantification of odor attraction and persistence

We previously investigated larval responses towards the aversive odor Geranyl Acetate (Kreher et al., 2008; Vogt et al., 2021). To characterize attraction towards appetitive odors, we now employed an assay using a larger experimental arena and a relatively small odor source. In this setup, larvae showed no significant behavioral response to Geranyl Acetate, responding similarly to the solvent control (H₂O; Fig. 1B/D). In contrast, we detected significant attraction towards the appetitive odor EA. As odor preference can vary considerably depending on odor concentration and experimental setup (Kreher et al., 2008; Kromp et al., 2024), we aimed to characterize odor-directed behavior beyond the conventional preference index (PI), which typically summarizes behavioral responses in a single mean value. Specifically, we asked how attraction develops over time, how many larvae approach the odor source, and how long they dwell there. These complementary parameters provide a more detailed picture of odor-directed behavior, capturing not only attraction but also the persistence to remain close to an odor source. Our results demonstrate that different behavioral components can be differentially affected by neuronal manipulations, indicating that odor preference, source occupancy, and persistence capture partially distinct aspects of olfactory-guided behavior. The value of such detailed behavioral quantification has also already been demonstrated in studies investigating innate larval responses, learning and memory in adult flies and odor tracking in mice (Fishilevich et al., 2005; Kromp et al., 2025; Liu et al., 2020; Stea et al., 2026).

### Broad requirement of olfactory processing neurons in the larval AL

EA is a strong food-related odor and one of the most robust attractants for *Drosophila* larvae (Kreher et al., 2008; Vogt et al., 2021). We therefore used it to investigate the cellular requirements for attractive odor responses. Silencing different olfactory processing neurons within the larval AL revealed that not only ORNs and uPNs are required for normal attractive odor response, but also the keystone LN and the cobra mPN (Fig. 1). The keystone LN has previously been shown to be required for normal head-sweeping behavior and responses to attractive odors in fly larvae and for orientation in odor gradients in flies (Odell et al., 2022; Santana et al., 2026; Taisz et al., 2023). In contrast, the cobra mPN was previously shown to contribute to responses towards aversive odors in larvae (Vogt et al., 2021). Interestingly, we found that despite the requirement for this neuron in persistence towards the attractive odor source, its silencing did not significantly affect the overall PI (Fig. 1H). These findings illustrate how detailed behavioral quantification can reveal neuronal contributions to odor-guided behavior that may be missed when relying solely on conventional PIs.

### Hunger-dependent modulation of odor approach and persistence

Food deprivation induces a range of behavioral adaptations in *Drosophila* larvae that are thought to enhance foraging success, including increased locomotor activity, selection of more nutritious food sources, and attraction towards a broader range of stimuli (Brünner et al., 2020; Mahishi et al., 2021; Vogt et al., 2021). However, the extent to which food deprivation enhances attraction towards odors has varied considerably across studies (Odell et al., 2022; Sen et al., 2026; Slankster et al., 2020). We therefore used our detailed behavioral analysis to characterize the effects of food deprivation on attraction towards three different appetitive odors (EA, PA, 1-P). Across all three odors, food deprivation significantly enhanced all or at least two of the three behavioral parameters analyzed (Fig. 2A–C). Although the specific parameters reaching significance differed between odors, the overall pattern consistently indicated enhanced odor-directed behavior following food deprivation. This suggests that variability in individual behavioral measures can obscure hunger-dependent effects when relying on single parameters, whereas combining complementary measures provides a more comprehensive characterization of state-dependent changes in odor attraction.

### Conserved role of serotonin in hunger-dependent modulation

Serotonin is an evolutionarily conserved regulator of energy homeostasis, feeding and satiety (Feijó et al., 2011). Studies across invertebrates have established its important role in the neural control of feeding behavior (Tierney, 2020). We found that serotonin is also required for hunger-dependent modulation of appetitive odor responses in *Drosophila* larvae (Fig. 2). Although serotonin-deficient larvae retained their attraction to odors, food deprivation failed to enhance their odor preference or persistence at the odor source. Thus, serotonin is required to adapt foraging behavior to nutritional state, promoting not only approach to normally aversive cues, but also the investigation and exploitation of food sources.

The serotonergic CSD neuron was previously shown to be sufficient to induce a hunger-dependent behavioral switch from aversion to attraction (Vogt et al., 2021). For already appetitive odors, however, we found contributions from a broader set of serotonergic neurons (Fig. 3). Silencing individual serotonergic populations generally did not abolish odor preference or hunger-dependent enhancement of the PI but reduced specific aspects of odor-source engagement. Silencing either Trh-GAL4-positive neurons or the CSD neuron reduced occupancy and/or dwell time in food-deprived larvae. These findings suggest that multiple serotonergic populations contribute to the full behavioral response to appetitive odors, potentially through partially redundant or complementary mechanisms. Thus, the serotonergic modulation of appetitive odor responses appears to involve a broader neuronal network than the previously described modulation of responses to an innately aversive odor. Such modulation could also involve higher-order olfactory circuits, including the mushroom body, which receives input from uPNs and mPNs and is itself subject to serotonergic modulation in adult flies and potentially larvae (Ganguly et al., 2020; Huser et al., 2017; Ries et al., 2017; Sayin et al., 2019). Future experiments will address whether optogenetic activation of individual cell types or populations of serotonin neurons are sufficient to induce odor preference and persistence. The hunger-dependent increase in locomotor speed was unaffected by silencing serotonergic neuronal subsets. This may reflect the restricted neuronal coverage of our genetic manipulation, which combined TNT expression with *tsh-GAL80*-mediated *GAL4* suppression in the VNC. Together, these findings raise the possibility that hunger-dependent locomotor modulation is mediated by serotonergic circuits in the VNC rather than by the serotonergic populations in the central nervous system targeted here (Becnel et al., 2011; Huser et al., 2012, 2017), potentially similar as in adults (Howard et al., 2019).

### Serotonin modulation via different receptor subtypes in the larval AL

Serotonin acts through distinct 5-HT receptor subtypes, which can mediate excitatory or inhibitory effects. In *Drosophila*, five 5-HT receptors have been identified, most of which are expressed in the adult AL and at least two of them are expressed in the larval AL - the inhibitory 5-HT1AR and the excitatory 5-HT7R (Becnel et al., 2011; Dacks et al., 2009; Dorn et al., 2024; Huser et al., 2017; Salman et al., 2026). The effects of serotonin depend on the regional distribution of receptor subtypes and their downstream circuit connections (Banu et al., 2023; van Galen et al., 2021). Invertebrate models provide powerful opportunities to dissect this local serotonergic modulation at the level of individual cells and receptors. Consistent with this, distinct serotonergic circuits in adult flies regulate specific appetitive behaviours and state-dependent feeding decisions (Dorn et al., 2024; Y. He et al., 2021).

Here, we show that neurons expressing either 5-HT1A or 5-HT7 receptors contribute to appetitive odor responses, although their behavioral phenotypes suggest different functional roles (Fig. 3 C-D). Silencing 5-HT1A receptor-expressing neurons left odor responses under fed conditions largely intact but prevented the hunger-induced enhancement of PI, occupancy, and dwell time. In contrast, silencing 5-HT7 receptor-expressing neurons reduced odor-source occupancy and dwell time already under fed conditions, with similarly reduced responses in food-deprived larvae. These findings are largely consistent with our previous work and that of others (Huser et al., 2017; Vogt et al., 2021). Ablation of 5-HT7R-expressing neurons using *hid/reaper* did, however, not affect appetitive responses to amyl acetate or benzaldehyde in the study by Huser et al. This discrepancy may reflect differences in assay design and the higher odor concentrations used in that study, which also reported only PIs. In the context of aversive odor modulation, 5-HT7R was localized to uniglomerular projection neurons (uPNs), whereas 5-HT1AR was associated with a subset of local interneurons (Vogt et al., 2021). As 5-HT1A receptor-expressing neurons appear to be particularly important for hunger-dependent modulation of appetitive odors, whereas 5-HT7 receptor-expressing neurons contribute to normal appetitive olfactory behavior, we further investigated the cellular requirements for 5-HT1A receptor signaling in the larval AL.

### Serotonin modulates 5-HT1AR expressing PNs in the fed and food deprived state

We selectively knocked out 5-HT1AR in different cell types of the larval AL and assessed odor preference in fed and food-deprived larvae (Fig. 4). Knockout in ORNs and keystone LNs did not affect behavioral responses, suggesting that neither population requires 5-HT1AR for hunger-dependent modulation of responses to EA. This is consistent with our previous finding that ORN activity is not modulated by serotonin in response to the aversive odor Geranyl Acetate (Vogt et al., 2021). Moreover, ORNs do not receive direct synaptic input from the serotonergic CSD neurons (Fig. 5A)(Berck et al., 2016). Together, these findings argue against direct serotonergic modulation of ORNs, although modulation by other signals, such as insulin or neuropeptides, cannot be excluded (Ko et al., 2015; Luo et al., 2012; Odell et al., 2022; Root et al., 2011; Slankster et al., 2020). Similarly, 5-HT1AR knockout in keystone LNs had no behavioral effect, despite their substantial synaptic input from CSD neurons (Fig. 5A). This suggests that keystone LNs are modulated through other serotonin receptor subtypes or alternative signaling mechanisms, which are very likely excitatory. We hypothesize that keystone activity is inhibited in the fed state by the glutamatergic picky0 LNs, with this inhibition being released upon food deprivation, when picky0 activity decreases (Berck et al., 2016; Vogt et al., 2021). The resulting change in LN activity would suppress the aversion-promoting mPN pathway while enhancing the attraction-promoting uPN pathway (Fig. 5B).

**Figure 5.**
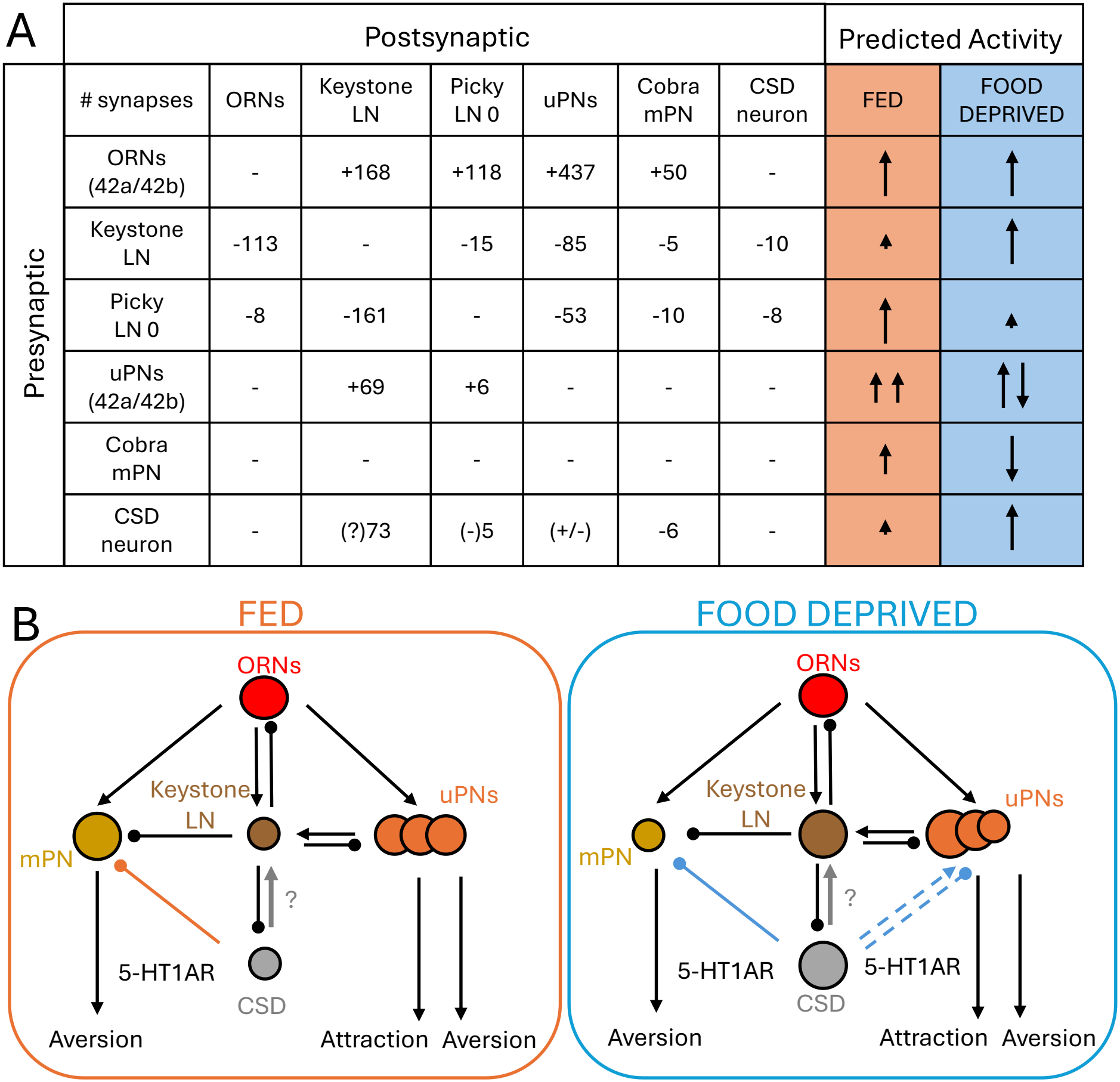
Hunger-dependent serotonergic modulation of the larval AL in response to attractive odors. **(A)** Number of synapses between all tested cell types and predicted activity levels in the different internal states based on findings from Vogt et al., 2021 and our present results. Sign of modulation is based on published neurotransmitter knowledge, CSD modulation depends on downstream receptor expression. We predict that keystone LN is less active in fed animals and more active in the food-deprived state. **(B)** Schematic of the neural connectivity of the tested cell types. In the fed state, all projection neurons are in a weakly active state, leading to an intermediate attractive behavior towards the odor. Activity of the cobra mPN (mPN) is affected by serotonergic inhibition from the CSD neuron. In the food-deprived state, CSD also modulates the activity of uPNs via non-synaptic transmission. In Vogt et al., 2021 we described modulation via the excitatory 5-HT7 receptor. Our present data suggests that 5-HT1A receptor activation reduces activity in at least a subset of uPNs when larvae are food-deprived.

We found that 5-HT1AR is required in both these projection neuron pathways, although with distinct behavioral consequences (Fig. 4D/E). Knockout in uPNs selectively attenuated the hunger-dependent enhancement of odor-source occupancy and dwell time, while leaving the increase in PI intact. This suggests that serotonergic signaling in uPNs contributes particularly to the sustained engagement with attractive odor sources under food-deprived conditions. In cobra mPNs, 5-HT1A receptor knockout already reduced odor-source occupancy and dwell time in fed larvae. Although food deprivation still increased dwell time, the response remained below that of food-deprived controls. This phenotype is particularly interesting in light of the proposed role of cobra mPNs in shifting odor valence towards aversion (Fig. 5B). We therefore speculate that serotonergic signaling through inhibitory 5-HT1A receptors normally counteracts the aversive influence of this pathway, thereby supporting attractive odor responses. The continued reduction in dwell time after food deprivation further suggests that this serotonergic influence contributes to achieving the full behavioral response under food-deprived conditions.

The behavioral consequences of 5-HT1A receptor knockout in uPNs are not straightforward to reconcile with the inhibitory nature of this receptor. One possibility is that 5-HT1A receptors are expressed only in a subset of uPNs with distinct functional contributions to odor processing (Fig. 5B) (Huser et al., 2017; Vogt et al., 2021). In this case, serotonergic inhibition could selectively suppress activity in particular olfactory channels, thereby changing the balance of information conveyed by the uPN population rather than simply reducing overall uPN output. The precise identity and functional role of these receptor-expressing neurons remain to be determined. The expression pattern of *5-HT1AR-GAL4* does not seem to include uPNs, however, the receptor might only be expressed in the food-deprived state or the expression pattern might not cover the full expression pattern. In adult flies, attractive and aversive odor responses are likewise processed through distinct uPN pathways and different subregions of the lateral horn (Das Chakraborty et al., 2022; Strutz et al., 2014). Moreover, 5-HT1AR expression has been reported in adult uPNs (J. He et al., 2020). Future experiments will show if the 5-HT1AR requirement is generalizable across odors.

Together, our findings suggest that serotonergic signaling fine-tunes the balance between parallel olfactory projection pathways with different contributions to odor-guided behavior. The requirement for 5-HT1A receptors in both uPNs and cobra mPNs, but with distinct behavioral consequences, suggests that serotonin does not simply increase or decrease overall olfactory activity. Instead, it may selectively modulate different components of olfactory processing, thereby influencing the balance between attractive and aversive influences on behavioral output. This provides a potential mechanism by which nutritional state can alter the behavioral significance of an odor without necessarily changing its sensory identity.

## CONCLUSION

Our findings establish serotonin as a key mediator of hunger-dependent modulation of olfactory-guided behavior in *Drosophila* larvae across valences. By combining detailed behavioral tracking with cell-specific circuit manipulations, we show that food deprivation enhances both attraction towards appetitive odors and persistence near odor sources. This modulation involves multiple serotonergic neuronal populations and distinct serotonin receptor-expressing cell types. Our findings reveal different functional requirements for 5-HT1A receptor signaling in parallel olfactory projection pathways. We propose that serotonergic modulation of these pathways adjusts the balance between attractive and aversive influences on olfactory-guided behavior. Together, our results provide insight into how internal nutritional state shapes sensory processing and adaptive foraging decisions.

## Supporting information

Supplement Data 1 Statistics

Supplement Data 2 Speed

## Statements

## Data availability statement

The original contributions presented in this study are included in the article and supplementary material. Raw tracking data will be available in an online deposit. Further inquiries can be directed to the corresponding author.

## Author contributions

HPN: Investigation, Formal analysis, Methodology, Software, Data curation, Validation, Visualization, Writing - original draft, Writing - review & editing. JE: Investigation, Methodology, Writing - review & editing. KV: Supervision, Conceptualization, Funding acquisition, Resources, Writing - original draft, Writing - review & editing, Visualization, Project administration.

## Acknowledgements

We would like to thank Silke Sachse and Einat Couzin-Fuchs for insightful discussions and feedback on the project and manuscript. We thank the Bloomington *Drosophila* Stock Center, the Straw lab and the Rosbash lab for fly stocks used in the behavioral experiments.

## Generative AI statement

The author(s) declare that Generative AI was used in the creation of this manuscript. The authors declare that Generative AI was used to assist in the preparation of this manuscript. The tools were utilized solely for text paraphrasing and grammar correction to improve clarity and readability. The authors have carefully reviewed and verified all AI-generated text and take full responsibility for the final content of the manuscript.

## SUPPLEMENT FIGURES

**Supplement Figure 1:**
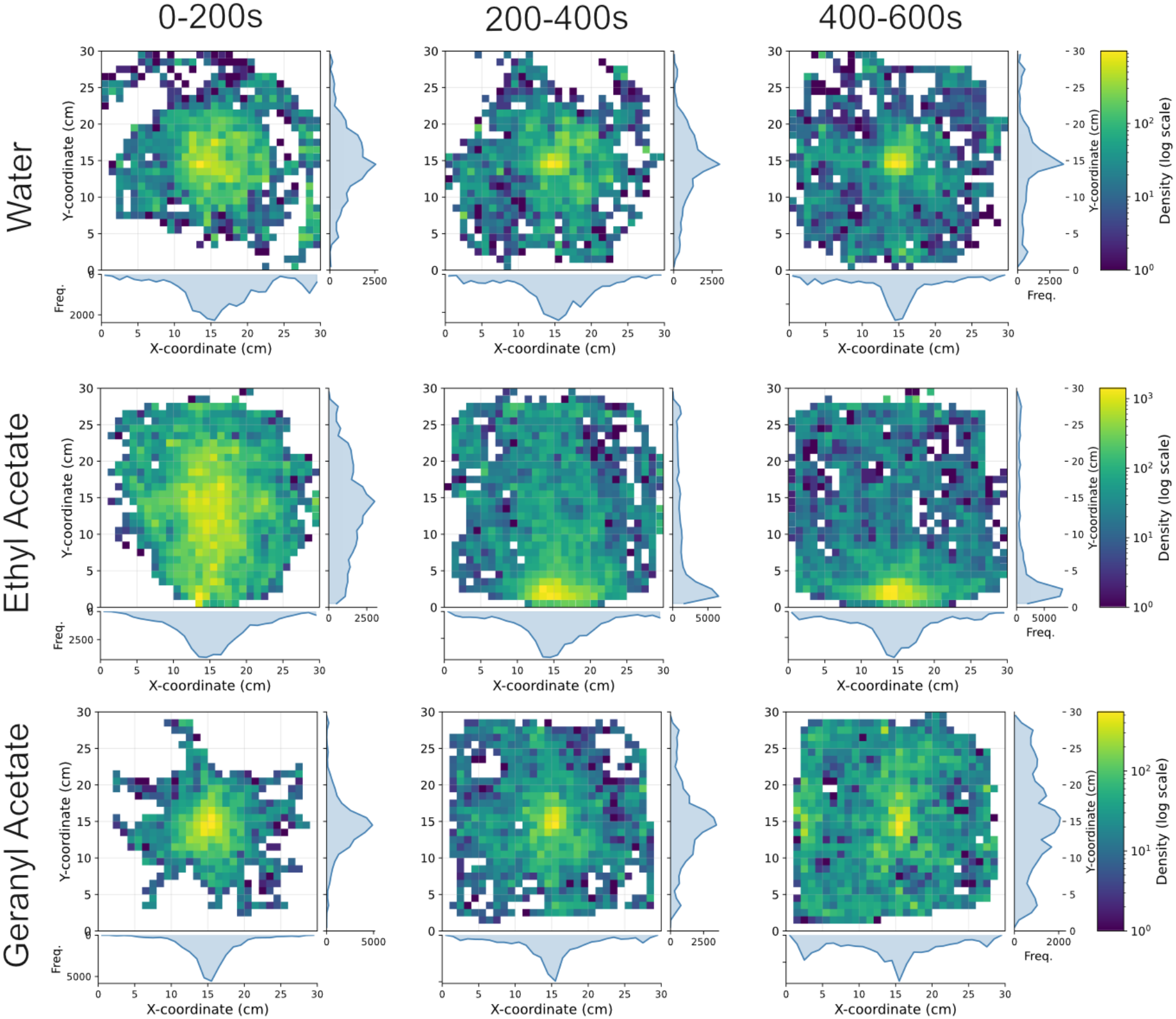
Distribution of larvae over time in response to different stimuli. Heatmaps showing distribution of larvae over three different 200s time bins in the experimental arena. Larvae start in the center and then disperse over time. The stimulus is presented in a cup on the bottom border of the arena. First row: response to the solvent Water. Second row: response to the odor Ethyl Acetate in a concentration of 10^−3^. Third row: response to the odor Geranyl Acetate in a concentration of 10^−3^.

**Supplement Figure 2:**
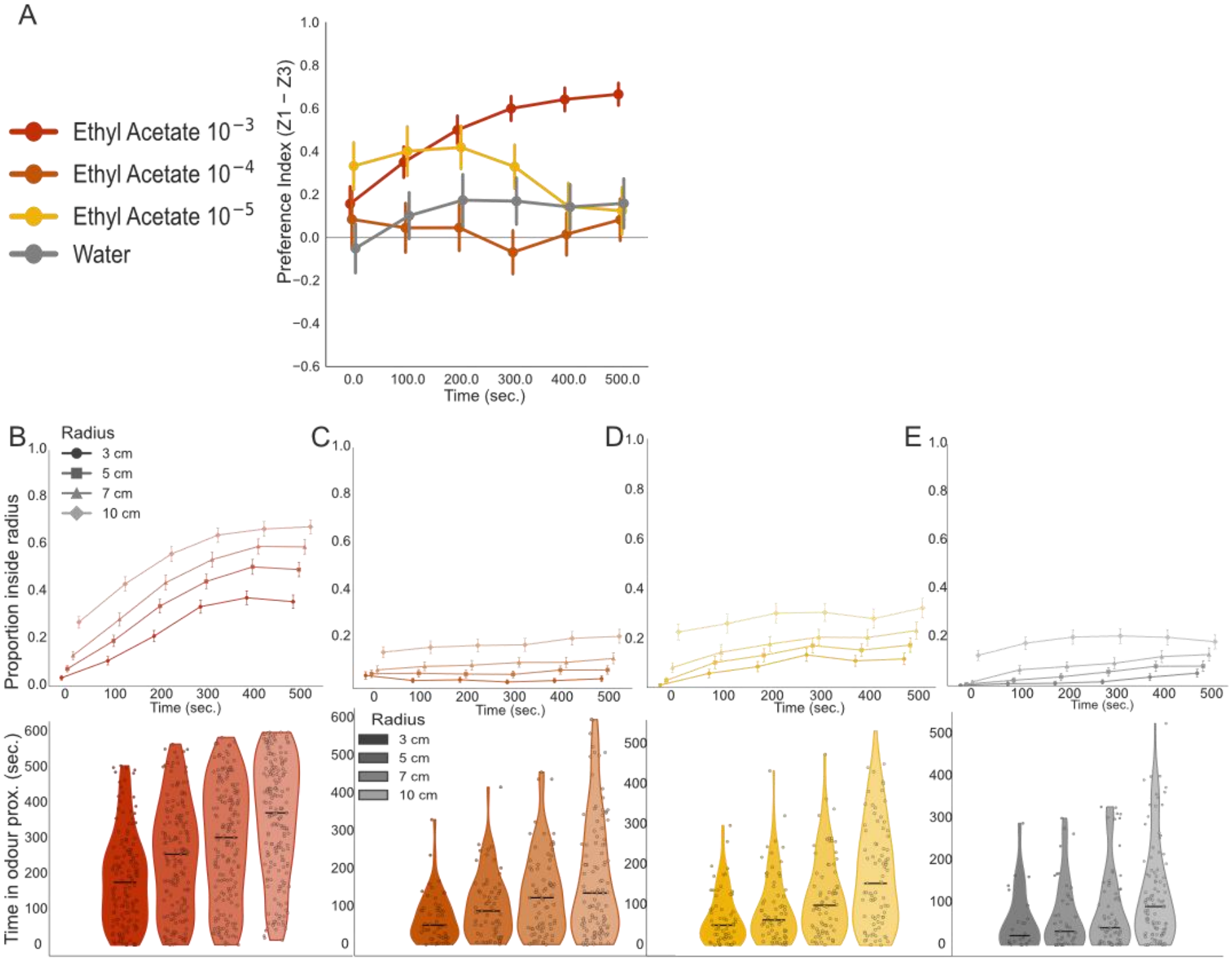
Responses to H_2_O and EA at three different concentrations and different odor occupancy radii. **(A)** Preference Index in response to H_2_O or EA in three different concentrations (10^−3^-10^−5^). Larvae respond to EA in the highest concentration and show attraction, however, this attraction is not detected at lower concentrations. Larvae show no response to the solvent H_2_O. **(B)** Odor occupancy and dwell time for different radii around the odor source (3,5,7,10cm) for EA 10^−3^. **(C)** Odor occupancy and dwell time for different radii around the odor source (3,5,7,10cm) for EA 10^−4^. **(D)** Odor occupancy and dwell time for different radii around the odor source (3,5,7,10cm) for EA 10^−5^. **(E)** Odor occupancy and dwell time for different radii around the odor source (3,5,7,10cm) for H_2_O.

**Supplement Figure 3:**
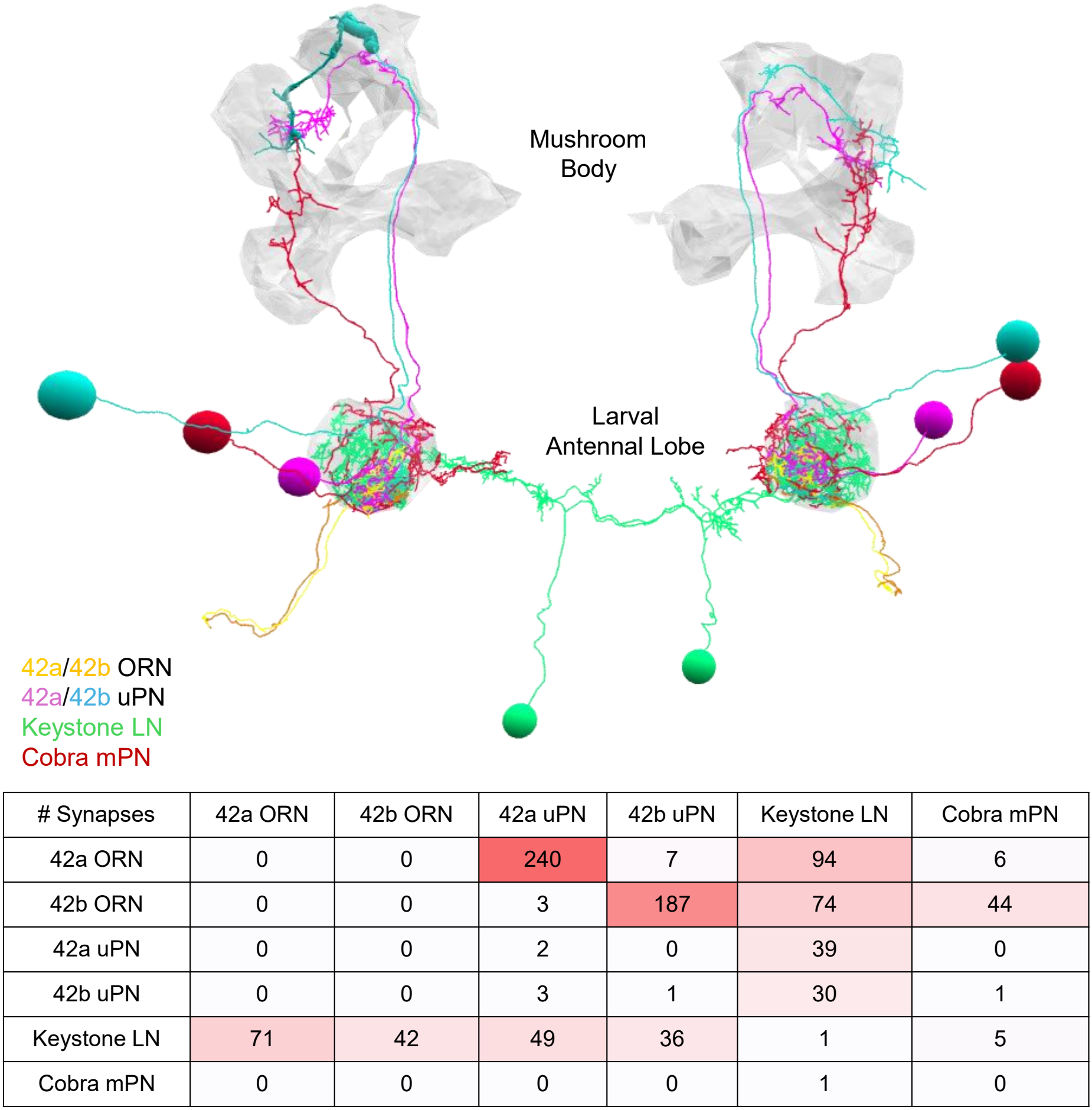
Synaptic connectivity of functionally characterized cell-types in the larval AL. EM reconstruction of different olfactory processing cell-types. Depicted are the main ORNs and uPNs that are activated by the odor Ethyl Acetate (OR/uPN42a; OR/uPN42b). The table shows all synaptic connections between the depicted cell types based on CATMAID analysis and data from Berck et al., 2016.

